# Motor Coupling to Speech-Derived Rhythms: An Information-Theoretic Approach

**DOI:** 10.64898/2026.12.19.774978

**Authors:** Paulina F. Wodarz, Akbar Hussain, Gregory Hickok

**Affiliations:** Department of Linguistics, University of California, Berkeley; Department of Cognitive Sciences, University of California, Irvine

## Abstract

Although speech lacks the temporal regularity typically associated with rhythmic entrainment, its quasi-rhythmic structure may nevertheless provide useful information for auditory-motor coordination (Poeppel & Assaneo 2020). This study explored how much of the temporal information in speech-derived rhythms was utilized by listeners’ motor behavior through a tapping task. Sixteen participants tapped along to beat sequences derived from vowel onsets in natural English sentences and to rate-matched, quasi-rhythmic control sequences, in first-exposure (Only) and Repeat conditions. We adapted information-theoretic methods from neural coding (Strong et al.1998, Repp 2005) and used cross-validated predictive models to quantify two things: the source information each stimulus type encodes, and the information that this stimulus timing adds to tap prediction beyond participants’ own motor history. Control sequences carried about three times more predictive information than speech (2.61 vs. 0.88 bits/onset), even while onset rates were nearly identical. In absolute terms, this stimulus timing improved tap prediction for both speech (0.125 bits/tap) and control (0.210 bits/tap). For both, the main predictor was the phase elapsed since the most recent onset, rather than interval-to-interval transitions. Relative to the information available in each source, however, participants used a larger share of speech timing than control timing (11.8% vs. 6.6%; in repeated condition: 12.4% vs. 4.7%). Across repetitions, taps to control rhythms also became more predictable from motor history and less dependent on the stimulus, while reliance on speech timing stayed stable. These findings suggest that speech-derived rhythms are not just more irregular, but altogether utilized differently, and demonstrate that vowel-onset timing alone, without segmental content, is enough to influence motor behavior.

## 1. Introduction

Neuroscience research argues for a tight rhythmic coupling between auditory and motor speech systems. Poeppel and Assaneo (2020) argue that the characteristic (quasi-)rhythmicity of the acoustic speech envelope (∼4-8 Hz amplitude modulation) arises in part from the constrained rhythm of coordinated articulatory movements. In turn, cortical activity during speech perception tracks the quasi-rhythm of incoming syllables in the form of neural oscillation entrainment. Neural oscillations, which are rhythmic fluctuations in the electrical activity of large neuronal populations, alternate between periods of higher and lower excitability. They occur in characteristic frequency bands: the theta band (∼4–8 Hz) approximately matches the rate at which syllables occur in speech. “Coupling” (otherwise called entrainment or phase-locking) refers to a consistent timing relationship between such oscillations and an external stimulus. Oscillation entrainment is thought to align high-excitability phases of oscillation with incoming information, allowing listeners to anticipate its timing (Giraud & Poeppel, 2012).

The quasi-rhythmic nature of speech, however, raises questions about the utility of rhythmic entrainment in predicting the timing of subsequent syllables: if the signal is variable at the utterance level, how much benefit does it actually provide? Attempts to answer this question have typically manipulated the temporal structure of speech and then measured the effect on perceptual accuracy (Aubanel et al. 2016; Aubanel and Schwartz, 2020; Doelling et al. 2014). But such manipulations may alter phonetic content as well, making it hard to attribute changes to rhythmic prediction itself.

Here we take a different approach, asking the question: how much information does the speech rhythm itself contain with respect to predicting subsequent beats in that rhythm? We measure this by asking listeners to tap in synchrony to sequences of speech-derived beats and then use information theory to quantify how much uncertainty about the timing of a listener’s behavior is reduced by knowing the stimulus. In Shannon’s (1948) framework, entropy quantifies the uncertainty in a signal, and mutual information quantifies how much of that uncertainty is shared between two signals (that is, how much knowing one reduces uncertainty about the other), expressed in bits. Listeners’ ability to tap along to an external rhythmic stimulus may provide a behavioral measure reflecting the signal’s information.

Tapping provides an appropriate measure due to humans’ ability to synchronise their movements to an auditory beat in a predictive manner with high flexibility across various tempos. This ability is called beat perception and synchronisation (BPS; Patel, 2021; 2024). More specifically, BPS refers to our capacity to entrain to an auditory rhythm by coordinating motor movements to temporally align with perceived periodic beats. BPS is crucial to human dance and musical behaviour (Patel, 2024), which are widespread across cultures (Savage et al., 2015), and develops early in childhood spontaneously from infants’ predisposition to move rhythmically (Winkler et al., 2009; Zentner & Eerola, 2010; Patel, 2021).

In previous behavioral studies of tapping along to speech, listeners tended to align their taps near vowel onsets without being instructed to do so (Allen, 1972; Rathcke et al., 2021; Rathcke & Lin, 2023, Lin & Rathcke 2020). Vowel onsets may therefore demarcate a point at which syllabic gestures become prominent, making them salient points for auditory-motor coupling in perception. Following this idea, the present approach isolates vowel onsets in speech in order to present them as a simple rhythm. We then ask how much information is available in the source, and how much of that temporal structure is subsequently reflected in listeners’ taps. The logic draws on neural coding, where information theory has been used to estimate how much information a neuron’s spike train carries about a stimulus (Strong et al., 1998). Tap sequences are analogous, because they can be treated as trains of discrete events, whose timing is partly driven by the stimulus and partly by the listener’s own motor tendencies.

### The present study

The present study asks whether listeners’ tapping reflects sensitivity to the quasi-rhythmic temporal structure of natural speech, and whether these quasi-rhythms may be learned. Participants tapped along to beat sequences placed at the vowel onsets of naturally produced sentences, and to rate-matched control sequences. Using cross-validated, model-based estimates of predictive information, we quantify (1) how much predictable temporal information each stimulus type makes available, (2) how much stimulus information listeners’ taps express beyond what their own recent tapping predicts, and (3) the ratio of the two, an index of how efficiently listeners use the temporal information available to them.

If the auditory-motor coordination mechanism is tuned to the quasi-rhythmic timing of speech (Hickok, 2024; Xu, 2024), listeners may be able to use the temporal information in speech rhythms at least as efficiently as that in control rhythms, despite speech’s greater irregularity. Comparing stimuli heard once with stimuli heard repeatedly tests whether exposure to a specific utterance’s timing increases the stimulus information expressed in tapping, as expected if listeners can learn utterance-specific rhythmic targets.

## 2. Methods

Seventeen undergraduate students from the University of California, Irvine, were recruited through SONA and received course credit for participation. All participants provided informed consent prior to participation, and experimental procedures were approved by the Institutional Review Board (Protocol No. 20054570).One was excluded from analysis, leaving 16 participants in the analyzed sample (14 female, 2 male; ages 18–24, median = 20). All were right-handed. Nine reported a musical background, which was defined in a survey as experience playing an instrument or singing; seven reported none. Seven reported speaking more than one language (this included Korean, Farsi, Spanish, Mandarin, German, Arabic, Vietnamese, and ASL). A more detailed survey of music engagement, rhythm-related activities, and language history was also collected and retained for future analyses.

### Stimuli

Speech stimuli were derived from the LibriSpeech Corpus (Panayotov et al., 2015). One hundred sentences of 4-6 seconds duration were transcribed and the number of vowels counted by two undergraduate assistants. Vowel onsets were extracted from each sentence using a Praat script, which used an energy-based detection algorithm. The algorithm identified onset times from the amplitude envelope of the recordings, which were then compared with the manual counts to ensure accuracy. At each vowel onset, a metronome click sound was inserted, creating 71 unique speech rhythms corresponding to 71 unique sentences.

Quasi-rhythmic control rhythms were constructed using MATLAB (v2024b) to match the speech rhythms duration and number of onsets by defining Poisson distributions. Each control sequence was rate-matched to a corresponding speech stimulus, such that the number of onsets per unit time was comparable across conditions. The control sequences were not strictly isochronous, containing an irregular burst onset followed by a series of beats at a more consistent inter-onset interval (IOI). The minimum IOI was set to 0.2s (5 Hz) to match the natural syllable rate. The distribution of IOIs is modelled by condition in Figure 1 below (control more evidently concentrates around a consistent IOI). Figure 1 below (control more evidently concentrates around a consistent IOI).

**Figure 1.**
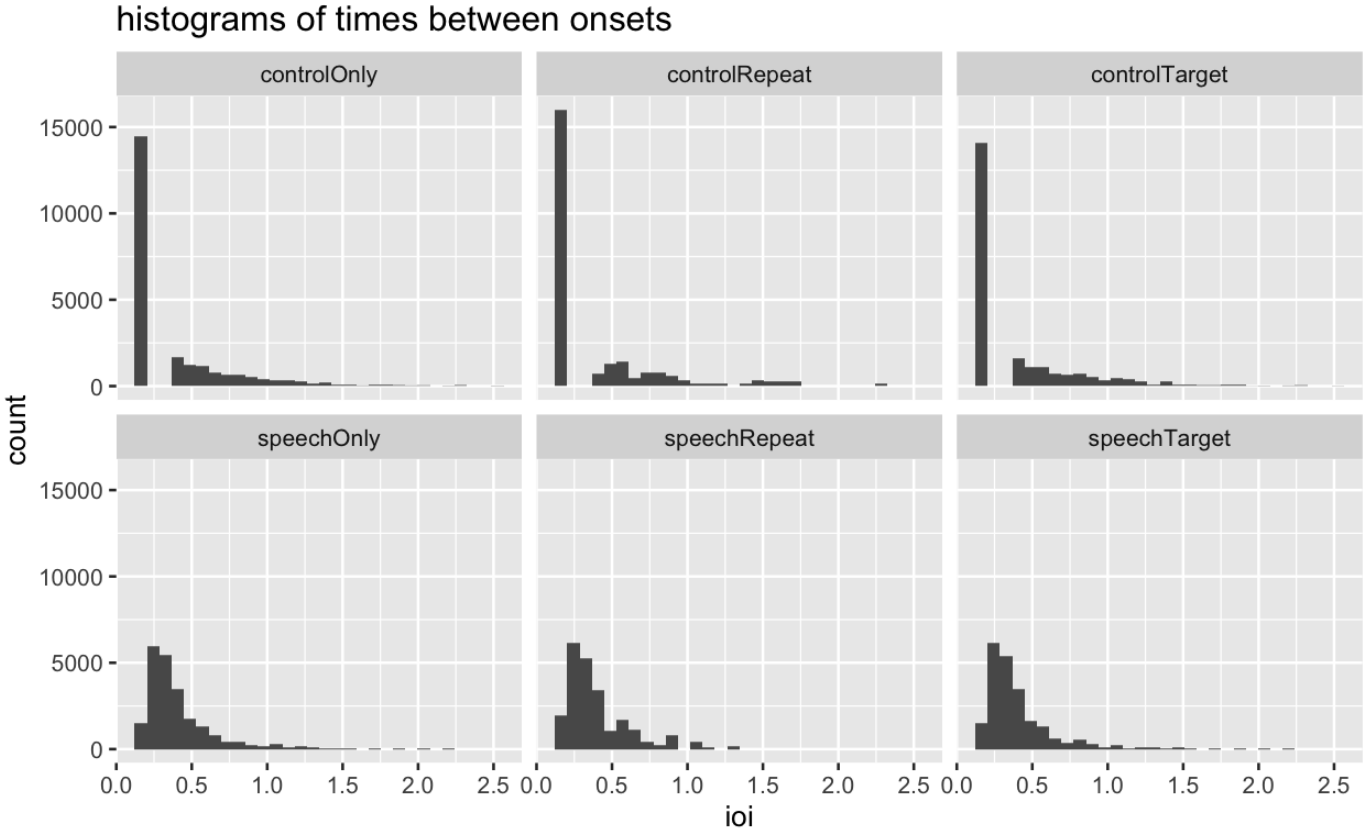
Distribution of inter-onset intervals (IOIs) in speech and control stimuli by condition. Control IOIs concentrate near 0.2 s, whereas speech IOIs are more widely distributed.

### Design

The experiment also included three within-subject conditions: an Only (unique) condition, in which each stimulus was presented once, a Repeat condition, in which the same stimulus was presented multiple times across the session, and a Target condition, wherein target rhythms were presented interleaved with ‘distraction’ beats. Speech and Control trials were presented in both conditions. Overall onset rate of speech versus control was kept similar (2.47 onsets/s for speech, 2.48 for control), holding other factors constant while introducing temporal irregularity. Each condition (only, repeat, target) and rhythm type (speech vs control) was presented 4 times in a randomised block design, totalling 24 blocks, each lasting approximately 60-70s. Blocks consisted of 10 rhythms played consecutively, followed by a self-paced rest period.

### Procedure

Participants first completed a music background and demographic questionnaire. The tapping task took place in a quiet soundbooth and participants were asked to wear headphones. The experiment was presented in PsychoPy (v2025.2.1, Peirce et al., 2019) and participants were instructed to tap along to the rhythms by pressing the spacebar on the keyboard. Before beginning, each participants’ tapping ability was checked using a metronome across various tempos, and they each completed a practice block. A 5 second visual countdown started each block followed by a grey screen with a white fixation cross. The experiment was self-paced such that participants could start the next block when ready. Participants were tested individually, and were instructed to synchronize their tapping with each rhythm from its first presentation, without a prior listening phase.

### Data preprocessing

Tap times were recorded via PsychoPy, and then converted to comparable coordinates by aligning the trial onset to the audio stimulus’ onset. Trials were only retained for analysis if the number of recorded taps was at least 50% of the number of stimulus onsets in that trial. (17 participants originally, 1 discarded). For each retained trial, prediction samples were constructed for each tap position. For each, log of the next ITI was the target, along with: the two preceding log inter-tap-intervals (ITIs) (to characterize the participant’s own recent tapping tempo), the two most recent stimulus IOIs, and log elapsed time since the most recent onset. This was used in the information-theoretic analyses described below.

Information-theoretic analyses were implemented in Python; other analyses were conducted in R (R Core Team, 2025).

## 3. Analytic approach

The analysis adapts the logic of information estimation from the neural coding literature. Strong et al. (1998) quantified the information carried by a neural spike train using direct entropy estimation, subtracting the noise entropy (response variability given the stimulus) from the total entropy to obtain the information transmitted. We apply the same logic to tapping, estimating the stimulus information expressed in participants’ taps in bits per second. Unlike the non-parametric direct method, our approach is parametric: predictive information is defined as the mean cross-validated log-likelihood ratio between two nested probabilistic models, a fuller model and a reduced one, expressed in bits. This allows information in tapping behavior to be separated into motor-driven and stimulus-driven components, and avoids the very large number of repeated trials that direct estimation requires.

Two classes of model correspond (loosely) to the distinction between internal timekeeping and error correction in sensorimotor synchronization (Repp’s 2005; Jacoby et al., 2015). Repp describes phase correction as a largely automatic adjustment of the next tap based on the asynchrony between the previous tap and its corresponding onset. Period correction is an adjustment of the internal ‘clock’ or period, typically in response to tempo change. The *motor-only model* predicts each tap’s upcoming log inter-tap interval (ITI) from the participant’s own two preceding log ITIs, comparable to internal timekeeping. The *stimulus-informed model* adds the two most recently completed log stimulus inter-onset intervals (IOIs) and the log time elapsed since the most recent onset, the latter of which approximates phase correction. Stimulus information given motor history represents the predictive gain of the stimulus-informed model over the motor-only model, in bits per tap; a positive value indicates that stimulus timing improves out-of-sample prediction of the next tap beyond the participant’s own recent tapping. Both models were Bayesian ridge regressions with Gaussian predictive distributions, evaluated with five-fold cross-validation in which folds were grouped by trial. Bits per tap were converted to bits per second by multiplying by the number of predicted taps and dividing by the total duration of the analyzed trials.

The predictable temporal information inherent in each stimulus type was estimated with a separate *source model*: a logistic regression predicting whether an onset would occur in each 20-ms bin from elapsed time since the last onset and the two preceding IOIs, relative to a constant-rate baseline model. Cross-validation folds were grouped by stimulus. Source information was expressed in bits per onset and converted to bits per second by multiplying by the stimulus type’s onset rate; it reflects how much temporal structure the stimulus provides regardless of how participants respond to it. A utilization index was defined as each participant’s behavioral information rate divided by the source information rate for that stimulus type.

## 4. Statistical analysis

Participant-level information measures were compared between Speech and Control stimuli using paired t-tests, and stimulus-driven information was tested against zero using one-sample t-tests, separately for the Only and Repeat conditions. P-values were adjusted using the Holm-Bonferroni procedure (Holm, 1979), which controls the familywise error rate as strictly as Bonferroni correction but is uniformly more powerful. Tests were grouped into two families, which were defined beforehand.

1) The tests for our main hypotheses: one-sample tests of stimulus information given motor history against zero, for each stimulus type in each condition (4 tests); Speech vs. Control comparisons of the behavioral information rate (bits/s) and of the utilization index, in each condition (4 tests); 8 tests in total.

2) Exploratory tests decomposing stimulus information: Speech vs. Control comparisons, in bits/tap, of stimulus information given motor history and of its IOI-based and phase-based components, in each condition (6 tests). These analyses were exploratory and are interpreted accordingly.

Holm-corrected p-values are reported throughout.

## 5. Results

### Source Information

The two stimulus types differed substantially in their intrinsic predictability: Control beats encoded 2.61 bits/onset (6.48 bits/s), while Speech-derived beats had 0.88 bits/onset (2.17 bits/s) (approximately 3 times less, see Table 1). Importantly, onset rates were still nearly the exact same across stimulus types, confirming that the difference in source information reflects temporal structure rather than the amount of onsets. Further analysis of the model’s features indicated that the phase component (time elapsed since the most recent onset) accounted for the large majority of this advantage, while interval-to-interval transitions held less weight in the models of either stimulus type.

**Table 1.** Behavioral Predictive Information (Only Condition).

| **Stimulus measure** | **Speech** | **Control** | **Interpretation** |
|---|---|---|---|
| Total predictive information | 0.88 bits/onset | 2.61 bits/onset | Control ~3.0x Speech |
| Onset rate | 2.47 onsets/s | 2.48 onsets/s | Nearly identical |

In the Only condition (in which each stimulus was presented for the first time) stimulus properties significantly improved out-of-sample prediction of participants’ taps in both groups. The speech stimulus provided 0.125 ± 0.020 bits/tap (one-sample t-test against zero: p_Holm < .001), and Control 0.210 ± 0.025 bits/tap (p_Holm < .001). Both values were above zero, indicating that stimulus timing did contribute predictive information about the next tap, beyond the participant’s own motor history. The absolute behavioral information was higher for Control than Speech (paired-samples t(15) = −4.45, p_Holm = .0028), which was expected given its greater predictability.

In the Only condition, most stimulus information came from phase rather than recent IOIs for both stimulus types (Speech: 0.109 vs. 0.016 bits/tap; Control: 0.155 vs. 0.055 bits/tap). Control exceeded Speech on the IOI component (p_Holm = .012), but the stimulus types did not differ significantly in their phase component (p_Holm = .091). Descriptively, then, it seems that participants were more influenced by the time elapsed since the most recent onset, rather than simply copying successive interval durations. This was done to a similar degree for both stimulus types; the Speech-Control difference in absolute behavioral information was driven mostly by Control’s greater use of recent intervals.

In the Repeat condition, stimulus timing again improved prediction of the next tap for both stimulus types (Speech: 0.125 ± 0.023 bits/tap; Control: 0.143 ± 0.023 bits/tap; both p_Holm < .001). However, Control’s absolute advantage was no longer present (Speech: 0.269 ± 0.056 bits/s; Control: 0.305 ± 0.050 bits/s; p_Holm = .557).

### Relative Utilization of Source Information

We then examined this behavioral information relative to the information available in each stimulus: how much are participants using the information that exists in the source? This was done by computing a relative utilization index *(U): R(behavioral) / R(source)*, where R(behavioral) is the behavioral information rate (bits/s) and R(source) is the source information rate (bits/s). For example: a utilization index of 0.10 means that behavioral information makes use of one tenth of the source rate.

In the Only condition, Speech showed a significantly higher utilization index than Control (Speech: 11.8 ± 2.1%; Control: 6.6 ± 0.8%; paired-samples t(15) = 3.14, p_Holm = .018). Despite encoding less than a third of the source predictive information, the Speech condition elicited a relatively larger share of that information in participants’ tapping behavior. The same pattern was observed in the Repeat condition (Speech: 12.4 ± 2.6%; Control: 4.7 ± 0.8%; p_Holm = .018). Together, these values indicate that tapping behavior did not scale proportionally with source predictability. Participants’ tapping utilized a larger share of Speech’s sparser temporal information; meanwhile, control’s more predictable structure was inversely expressed less.

**Figure 3.**
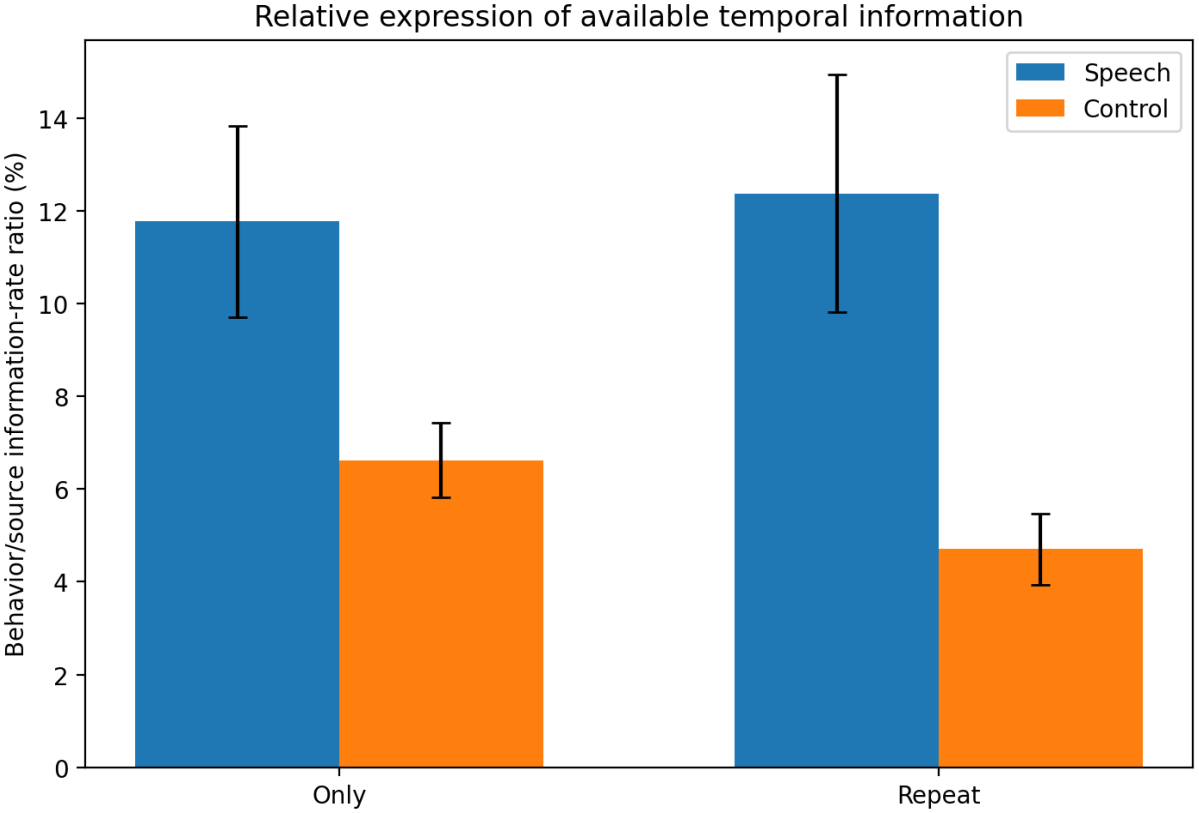
The stimulus information utilized (relative to source information) is higher for Speech in both conditions.

### Internalization of Rhythm Across Repetitions (Repeat Condition)

The Repeat condition presented the same stimulus to participants after having already heard that exact stimulus; therefore, we can ask whether participants’ reliance on the stimulus versus their own motor history changed over the course of the repetitions. In other words, when hearing a given rhythm for the nth time, will participants actively continue using information from the stimulus, or will they resort to continuing a pattern of their own tapping history?

For each trial, we computed a differential information score, D. This is defined as the difference between the trial-level behavioral predictive information and the motor-only predictive information:

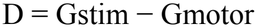

Positive values of D indicate that the stimulus contributed more predictive information about the next tap (beyond motor history) than the participant’s motor history (relative to a baseline model).

Decreasing D indicates a shift toward motor-history-driven tapping. We then estimated the slope of D across standardized repetitions separately for each participant and stimulus type, and tested these slopes against zero with one-sample t-tests; Speech and Control slopes were compared with paired t-tests (n = 16).

**Figure 4.**
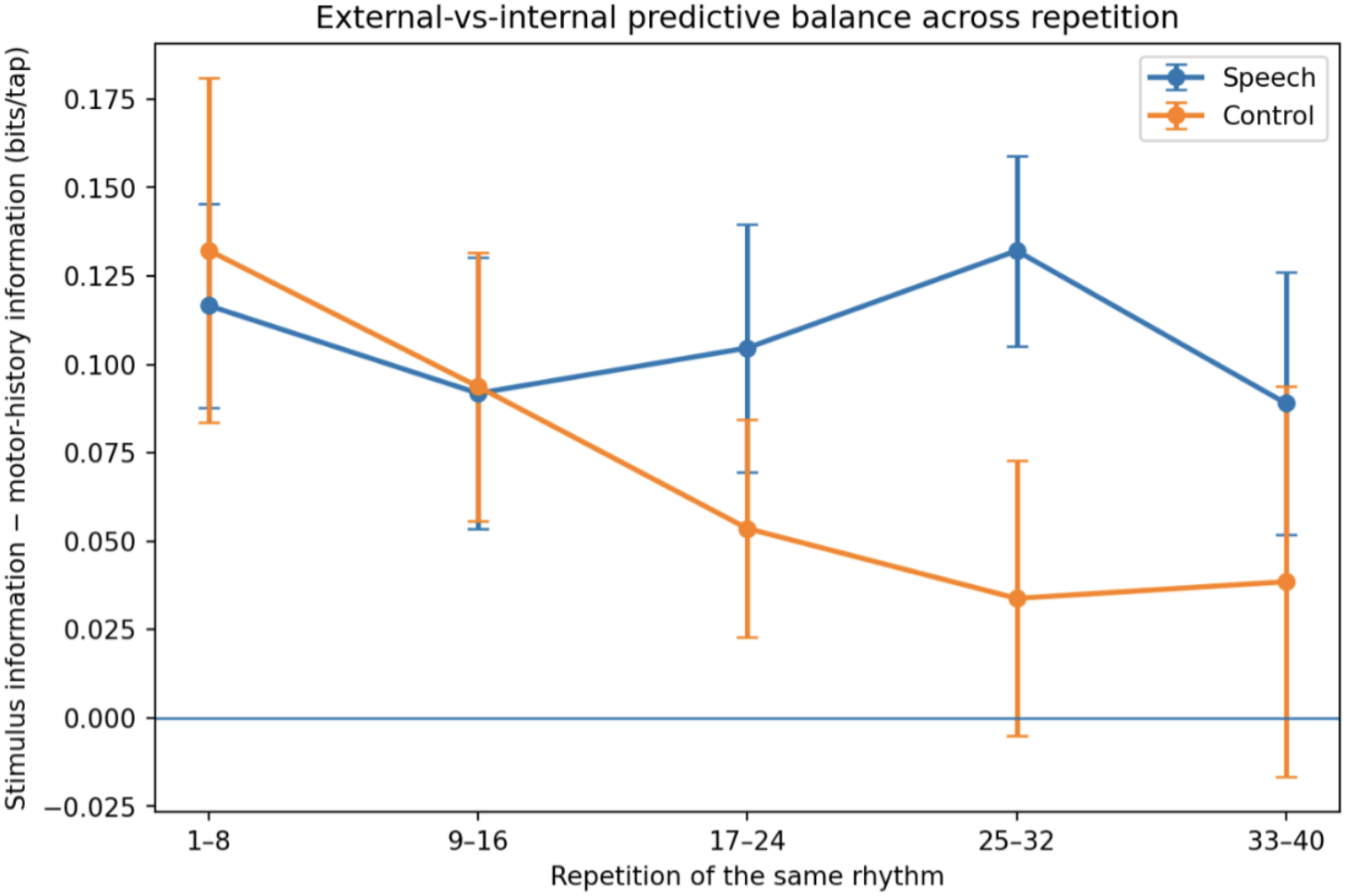
stimulus information utilized in the control condition steadily decreases over the course of a rhythm’s repetition; speech stimuli are, contrastively, utilized roughly the same amount throughout.

For Control, D decreased significantly across repetitions (slope β = −0.038, p_Holm < .001). This decline reflected two descriptive trends, neither significant on its own after correction: 1) the motor-only predictive information of the control condition increased over repetitions (β = +0.016, p_Holm = .117), suggesting that participants developed a stronger self-paced model for tapping. 2) the stimulus-derived gain decreased (β = −0.022, p_Holm = .117), which correspondingly reflects less reliance on the stimulus for tapping. This may indicate that increasingly familiar stimuli for the control condition leads participants to reproduce it from memory, rather than depending on ongoing stimulus input.

For Speech, the D slope was not significant (β = −0.010, p_Holm = .357). Additionally, neither the motor-history component (β = −0.005, p_Holm = 1.00) nor the stimulus-information component (β = −0.015, p_Holm = 1.00) showed a reliable trend across repetitions. Between the D slopes of speech and control, the difference did not survive correction (paired t(15) = 2.22, p_Holm = .084), nor did the difference in motor-history slopes (p_Holm = .220) or stimulus-information slopes (p_Holm = 1.00).

This suggests that the two stimulus types are not only utilized differently via coupling, but that this coupling may be affected in different ways by repeated exposure, although the direct Speech-Control comparison of slopes did not survive correction and warrants replication. Stimulus properties continue to inform tapping in the speech condition, throughout repetition trials; this is reflected in the fact that the slope does not significantly change. The artificial control rhythms, on the other hand, shift towards a self-paced tapping pattern, where taps are better predicted based on the participant’s own taping histories. This might be interpreted in the framework speech’s more variable temporal structure, which is less conducive to the development of a predictive motor model.

## 6. Discussion

Vowel-onset timing improved the prediction of taps beyond participant motor histories (0.125 bits/tap), therefore exhibiting measurable influence on tapping behavior. Comparing speech and control, less of this stimulus information was reflected in absolute terms, but relative to the information available in each stimulus, a larger proportion of this information was expressed in tapping for speech than for control rhythms. Furthermore, after repeated exposure to the same speech rhythms, participants’ taps continued to be informed by the external stimulus to a similar degree. On the other hand, taps to control rhythms became increasingly predictable from participants’ own motor history and less dependent on the stimulus. Both findings indicate that listeners are sensitive to speech timing, and more effectively utilize this timing compared to a control (without necessarily implying *successful* entrainment to a speech beat).

For both stimulus types, elapsed phase (the time since the most recent onset) contributed the most predictive information, with tapping behavior being likewise most influenced by phase. As phase was not consistent for the speech rhythms, this finding is consistent with the idea that temporal prediction does not necessarily require periodic input, (Rimmele et al., 2018), and that a periodic beat is not necessary for external timing to influence motor behavior.

Together, these results suggest that speech-derived rhythms are used *differently* from regular rhythms, not just less effectively. Speech timing offers less predictive structure, as expected, but this structure nevertheless influences tapping and participants continue to draw on the stimulus rather than settling into an internalized pattern. For control rhythms, increasing reliance on motor history is consistent with participants forming a stable internal model, reflecting what Repp (2005) describes as the internal timekeeper. Speech timing may resist this kind of internalization due to its irregularity, so listeners must continue to follow the signal as it progresses. One possibility, which the present data cannot test, is that everyday experience with irregular speech timing makes this kind of ongoing adjustment more familiar.

Most current sensorimotor synchronization research uses periodic stimuli (as supported by Repp’s 2005 review); the present study additionally supports the ability for irregular rhythms to influence tapping behavior. In the speech and music synchronization literature, speech rhythms are frequently treated as a degraded version of regular musical beats (Lidji et al., 2011; Lagrois et al., 2019). The present findings offer a different approach to understanding how speech rhythm is used.

Finally, the use of vowel onset rhythms offers another angle: prior work has shown that taps to speech tend to align near vowel onsets (Allen, 1972; Rathcke et al., 2021). The present results show that vowel-onset *timing*, omitting segmental content, can influence tapping alone. This supports the idea that they are usable temporal anchors. Further work might compare vowel onsets directly with alternative, or more specific landmarks, such as consonant onsets or stressed vowel onsets only.

### Limitations

Several limitations must be considered: without alternative-landmark sequences, the results cannot isolate what is specific to vowel onsets; future studies may seek to select vowel onsets versus consonantal landmarks. The control’s particular structure was also not isochronous: an irregular burst was followed by more regular beats, and speech-control differences are therefore specific to this control. The sample was small (N = 16), and participants’ language backgrounds were heterogeneous.

The utilization index also divides two quantities estimated with different models: The numerator (behavioral information) comes from Bayesian ridge regressions with Gaussian predictive distributions over continuous inter-tap intervals; the denominator (source information) comes from a logistic regression over binary onset bins. Both are expressed as cross-validated log-likelihood gains over a baseline model, in bits, and both were converted to bits per second, which puts them on a common scale. However, it is still important to note they are not the exact same kind of quantity.

The index also assumes that behavioral information scales proportionally with source information. However, if behavioral information instead increases sublinearly with source predictability (i.e. tapping can express only a limited amount of stimulus information however much is available), a less predictable source would yield a higher utilization index even if listeners processed both stimulus types identically. The higher utilization observed for speech may therefore partly reflect its lower source information rather than a speech-specific advantage. Future, updated analyses will address this, potentially by modeling the relationship between source and behavioral information across individual stimuli, or by comparing speech and control stimuli matched in source information.

### Broader implications

Speech is largely described as anisochronous (Roach, 1982; Dauer, 1983; Arvaniti, 2012; Nolan & Jeon, 2014). The present results quantify this idea from a new angle: speech timing contains less predictive information than a rate-matched control; however, the findings also add that this structure can nevertheless be utilized in motor behavior. The finding is tentatively applicable to everyday interaction, where speech rhythm timing must be tracked by listeners and speakers despite its own irregularity, as in turn-taking (Wilson & Wilson, 2005) or in the alignment of co-speech gestures with points of prominence (Leonard & Cummins, 2011). Methodologically, information-theoretic approaches have rarely been applied to sensorimotor synchronization with speech (for the use of transfer entropy to quantify interpersonal motor coupling, see Takamizawa & Kawasaki, 2019).

Separating stimulus information from motor history offers a potentially new way to explore how much influence a rhythm has on motor behavior.

Broadly, it raises the question of why the human auditory system might be particularly effective at utilizing the temporal structure of speech. This efficient utilization may be understood in light of evolutionary accounts of human beat perception and synchronization: although other species demonstrate some degree of BPS capacity, this is often very limited and requires explicit learning (Patel 2021). This cross-species contrast raises further important questions about its evolutionary origins or functional significance. The vocal learning and rhythmic synchronization hypothesis (VLH; Patel, 2006, 2021) posits that BPS relies on specialized neural circuitry that initially evolved to serve complex vocal learning. In its revised form, the hypothesis treats advanced vocal learning as a preadaptation for fortuitous BPS, providing intrinsic rewards for predicting the temporal structure of complex acoustic sequences. Gene-culture coevolution subsequently made BPS widespread in humans. In this framework, BPS extends machinery built for vocal imitation into non-vocal domains.

Hickok (2024) also links BPS to vocal motor control but posits that this mechanism involves the coordination of two systems: a supralaryngeal system (tongue, lips, jaw), which controls syllabic timing, and a laryngeal system, which controls pitch. Pitch changes are slow and must be planned in advance, while speech is quasi-rhythmic; the systems therefore cannot be coordinated by a periodic clock. For this reason, the two systems must align to a learned, utterance-specific auditory rhythmic target (Hickok et al., 2023; Hickok, 2024). In this framework, the neural underpinnings of BPS may be naturally attuned to tracking quasi-rhythmic timing in speech, and potentially supports the kind of relatively efficient motor coupling observed in these findings.

Future directions of the project may seek to replicate this at a slower frequency (∼3 Hz), or select only vowel onsets exhibiting acoustic correlates of lexical stress (i.e. longer durations, higher F0).

Additional parameters may be added to the stimuli, such as pitch, duration, or other sounds in place of a beat; grading the speech-rhythm according to stress may help identify which prosodic elements contribute to stronger speech-motor coupling, relative to purely rhythmic stimuli.

